# Uptake and role of asparagine in the energy metabolism of *Trypanosoma cruzi*

**DOI:** 10.64898/2026.11.30.770420

**Authors:** L. Marchese, F.S. Damasceno, R. O. O. Souza, M. Biran, F. Bringaud, M. B. Alencar, A. M. Silber

## Abstract

The protozoan parasite *Trypanosoma cruzi*, the causative agent of Chagas disease, depends on amino acids for core bioenergetic and developmental functions, including ATP production and host cell invasion. While aspartate’s role in energy metabolism and cell differentiation has been reported, the uptake and bioenergetic potential of its amidated form, asparagine, remain unknown. Here, we investigated asparagine uptake and its metabolic role in *T. cruzi*. Our results show that the uptake of asparagine in *T. cruzi* epimastigotes is an active process dependent on the plasma membrane H^+^ gradient, driven by a low-specificity, non-stereoselective system. Additionally, this transport system retains its activity at up to 50 °C and is more active in *T. cruzi* mammalian developmental stages. Asparagine was able to sustain cell viability during starvation, trigger mitochondrial O_2_ consumption, and maintain mitochondrial inner membrane potential. Remarkably, asparagine resulted in a more effective energy source than aspartate. ^1^H-NMR analysis revealed that asparagine catabolism leads to the excretion of alanine, an end-product not observed during aspartate utilization. These findings establish asparagine as a key bioenergetic substrate in *T. cruzi* and indicate that its superior bioenergetic performance arises from a markedly more efficient uptake and from a catabolism that can proceed both through conversion to aspartate and through an alternative, aspartate-independent route.

**Importance:** Chagas disease, caused by the parasite *Trypanosoma cruzi*, affects millions of people in the Americas and has no satisfactory treatment. During its life cycle the parasite moves between an insect vector and different tissues of mammalian hosts, environments that differ widely in the nutrients they offer. Surviving these shifts depends on the parasite’s ability to consume whatever nutrients are available. This study shows that asparagine, an amino acid long regarded only as a building block for proteins, is also a potent fuel for *T. cruzi*: it enters the cell through an energy-driven transport system that works fastest in the forms that live inside human cells, and it sustains survival and energy production better than the closely related amino acid aspartate. Because of the particular relevance of this pathway for the parasite, in comparison to its human host, these findings point to metabolic steps that could be exploited for new therapies.

## Introduction

*Trypanosoma cruzi* is the causative agent of Chagas disease, one of the Neglected Tropical Diseases (WHO 2026). *T. cruzi* has a complex life cycle, alternating between mammals and hematophagous triatomine hosts. The insects become infected when the parasites are taken in with the blood meal. In the insect midgut, they differentiate into epimastigotes, replicative forms that are not infective to mammals. Once the epimastigotes colonize the digestive tube and reach its terminal portion, they differentiate into metacyclic trypomastigotes (non-replicative forms infective to mammals) through a process called metacyclogenesis (Melo, Guarneri et al. 2020). When present in the rectal ampoule, the metacyclic forms are expelled with the feces during the next insect blood meal and can internalize the mammalian host through small skin wounds or mucosa. Once inside the mammalian host, they must invade its cells to differentiate into amastigotes and reach the cell cytoplasm. As the only replicative stage in mammals, amastigotes are responsible for the establishment of the infection. After several replication cycles, the intracellular amastigotes differentiate into non-replicative, infective, mammalian-cell-derived trypomastigotes in a complex and not well-understood process that includes an intermediate stage denominated intracellular epimastigote (Almeida-de-Faria, Freymuller et al. 1999). Trypomastigotes are released into the extracellular medium and can invade surrounding cells or reach the bloodstream, from where they can invade cells in other tissues or be taken by a new triatomine insect, spreading the infection (Martín-Escolano, Marín et al. 2022).

In both hosts, the parasite faces different environments (the bloodstream and the host-cell cytoplasm in mammals and the different regions of the triatomine’s digestive tube). To cope with the diverse biochemical composition of these environments, *T. cruzi* adapted its metabolism to different nutrients to resist unusual metabolic challenges, from sudden changes in its metabolic environment to severe starvation (Marchese, Nascimento et al. 2018, Alencar, Marsiccobetre et al. 2025). As a consequence, *T. cruzi* can consume carbohydrates such as glucose and fructose (Lehmann 1963), and amino acids such as serine (Ser), threonine (Thr) (Alencar, Girard et al. 2025, Faria, Eufrasio et al. 2025), histidine (His) (Barison, Damasceno et al. 2016), proline (Pro) (Sylvester and Krassner 1976, Paes, Suárez Mantilla et al. 2013, Mantilla, Paes et al. 2015, Barison, Damasceno et al. 2016), aspartate (Asp) (Zeledon 1960), alanine (Ala) (Girard, Crispim et al. 2018), glutamate (Glu) (Urbina and Crespo 1984, Cazzulo, Franke de Cazzulo et al. 1985), glutamine (Gln) (Zeledon 1960, Damasceno, Barison et al. 2018) and fatty acids (Wood 1975, Wood and Schiller 1975, Souza, Damasceno et al. 2021, Pagura, Dumoulin et al. 2023). Regarding asparagine (Asn), the amidated form of Asp, it was demonstrated that it is one of the first amino acids depleted from the *T. cruzi* epimastigotes culture medium during proliferation (Faria, Eufrasio et al. 2025).

Considering that Asn is preferentially scavenged from the extracellular medium by proliferating epimastigotes, and that its metabolism has Asp, an amino acid involved in the parasite´s bioenergetics and differentiation, as an obligatory intermediate, we studied herein the uptake and metabolic fate of Asn in *T. cruzi*. We characterized, for the first time for any trypanosomatid, Asn transport, its role in the parasite´s bioenergetics, and its excreted end products.

## Material and methods

### Parasites

Epimastigotes of *T. cruzi* (strain CL, clone 14) were maintained in the exponential proliferation phase at 28 °C in liver infusion tryptose (LIT) medium supplemented with 10% (v/v) heat-inactivated fetal calf serum (FCS) (Camargo 1964). Metacyclic trypomastigotes were obtained by *in vitro* differentiation from epimastigotes in the stationary proliferation phase, as previously described with minor modifications (Contreras, Salles et al. 1985). Briefly, the epimastigotes were incubated in triatomine artificial urine (TAU) medium for 2 h, and then supplemented with 2 mM Asp, 50 mM Glu, 10 mM Pro, and 10 mM glucose for 7 days at 28 °C. Metacyclic parasites were purified by ion-exchange chromatography using DEAE-cellulose resin as previously described (Teixeira and Yoshida 1986). Trypomastigotes, amastigotes, and intracellular epimastigotes were obtained as described (Tonelli, Silber et al. 2004).

### Transport assays

In general, transport tests were performed as previously described (Silber, Tonelli et al. 2002). Briefly, exponentially proliferating epimastigotes were harvested, washed twice in phosphate-buffered saline (PBS) (37 mM NaCl, 2.7 mM KCl, 8 mM Na_2_HPO_4_, 1.5 mM KH_2_PO_4_, pH 7.2), and resuspended in the same buffer at a cell density of 2 x 10^8^ cells mL^-1^. The cell suspension was distributed in tubes in aliquots of 100 μl/tube (2 x 10^7^ cells). The transport assay was initiated by the addition of 100 μl of traced 10 mM Asn (5 mM final concentration in the experiment) and 20 μCi of L-[^14^C(U)]-Asn (American Radiolabeled Chemicals, Inc.) in PBS. Transport was measured at 28 °C for 2 min unless otherwise specified. In all cases, the transport was terminated by adding 800 µl of stop solution (50 mM Asn in ice-cold PBS) and immediately cooling the samples at 4 °C. The non-transported radiolabeled substrate was separated from the cells by washing the parasites twice with ice-cold PBS and centrifuging (4,000 x *g*, 2 min, 4 °C). Finally, the parasites were resuspended in 100 µl of PBS, transferred to tubes containing 1 ml of scintillation liquid (Optiphase Hisafe III, Perkin-Elmer), and measured using a scintillator counter (Perkin-Elmer Tri-Carb 2910 TR). For each condition, a blank (zero-time incorporation) was also obtained by the simultaneous addition of the traced Asn solution and the stop solution. For each experiment, the radioactivity measured for the blank was subtracted from every experimental measurement.

#### Transport specificity

To analyze Asn transporter specificity, competition assays were performed using Asn at its *K*_M_^app^ concentration and potential inhibitors at 10 x *K*_M_^app^ relative to Asn. As a positive inhibition control, Asn was also used as an inhibitor of labeled Asn at a concentration of 10 x *K*_M_^app^. Considering that the inhibition value obtained for the 10 × *K*_M_^app^ Asn occurs with the transporter operating at *V*_max_ (2-times the velocity at *K*_M_^app^ Asn), unlike the other conditions, half of the *V*_0_ value obtained in this assay was considered to account for *V*_0_ at the previously characterized *K*_M_^app^.

#### Transport driving-force

To assess the dependence of Asn transport on intracellular ATP levels, the parasites were depleted of ATP by inhibiting the F_o_F_1_-ATP synthase by incubation for 30 min with 0.5 µg mL^-1^ oligomycin A (Manchola, Rapado et al. 2016, Alencar, Girard et al. 2025). The parasites were then immediately submitted to Asn transport measurements. To rule out a possible inhibition of the transporter by an off-target activity of oligomycin A, a similar experiment was conducted by adding oligomycin A to the parasites immediately before the Asn uptake measurement. Additionally, to confirm the role of ATP in Asn uptake, the parasites treated with oligomycin A were incubated with 3 mM glucose for 30 min to restore the cellular ATP levels through glycolysis. Then, the Asn transport was measured as previously indicated. To assess the possible plasma-membrane H^+^ gradient dependence, the velocity of Asn uptake was measured in the presence of 0.5 µM carbonyl cyanide-4-(trifluoromethoxy)phenylhydrazone (FCCP). FCCP treatment disrupts the H^+^ gradient across all cell membranes, including the mitochondrial inner membrane, causing the collapse of the mitochondrial inner membrane potential (ΔΨ_mt_) and therefore the reverse activity of ATP synthase, diminishing the intracellular levels of ATP. To discriminate whether an eventual diminution of Asn transport is due to the diminished ATP levels or to the disruption of the plasma membrane H^+^ gradient, the transport assay was also performed in the presence of a combination of 0.5 µM FCCP and 0.5 µg mL^-1^ of the ATP synthase inhibitor oligomycin A (which prevents ATP hydrolysis) as a control. In addition, the dependence of Asn uptake on positively charged ion concentrations was assessed. The possible dependence of the Asn transport system on the extracellular H^+^ concentration was measured by using buffers adjusted at different pH values (PBS for the range 6.0 – 7.5 or citrate for the range 5.0 – 6.5). To maintain a homogeneous pH during the assay, the previously washed parasites were resuspended in each corresponding buffer before starting the transport, and radioactive Asn was also prepared in each specific buffer. The effect of Na^+^ or K^+^ extracellular ions was determined by performing the transport assays in conventional PBS (145 mM Na^+^, 4.5 mM K^+^) or phosphate buffers containing only Na^+^ or K^+^. Choline (139.7 mM) buffer without Na^+^ or K^+^ was used as a control. To maintain a homogeneous buffer composition, parasites were washed and resuspended in the respective buffer, and the transport solution was prepared in each specific buffer.

#### Analysis of transport assay data

The scintillation counts per minute (*cpm*) corresponding to transported radiolabeled amino acid for each experimental point (*cpmi*) were calculated as in equation 1:

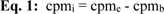

Where *cpm_e_* is the average *cpm* from triplicates after 1 min of incubation in the presence of radiolabeled amino acid, and *cpm_b_* is the average *cpm* from the background samples.

The amount of amino acid taken up by the cells was calculated as in equation 2:

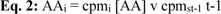

Where *AA_i_* is the transported amino acid, [*AA*] is the amino acid nanomolar concentration, *v* is the volume of radiolabeled amino acid solution in the experiment, *cpm_st_* is the total *cpm* measured for each added radiolabeled amino acid, and *t* is the time of incubation measured in minutes.

### Determination of the ability of Asn to maintain cell viability, the intracellular levels of ATP, and to trigger O_2_ consumption

Exponentially proliferating epimastigotes were washed twice by centrifugation (800 x *g*, 5 min) and resuspended in one volume of PBS. Then, the parasites were resuspended in PBS at a cell density of 5 x 10^7^ cells mL^-1^. To assess the ability of Asn to maintain cell viability, aliquots of 1 mL of the parasite suspension were supplemented (or not, as a control) with 5 mM Asn or Asp at 28 °C for 24 or 48 h. In addition, the parasites were also incubated in PBS supplemented with 5 mM Pro, a metabolite with a previously reported capacity to sustain the parasite´s viability as a sole metabolite (Barisón, Damasceno et al. 2016). The epimastigote viability was assessed using the 3-(4,5-dimethylthiazol-2-yl)-2,5-diphenyltetrazolium bromide (MTT) assay (Mosmann 1983) as previously described (Barisón, Damasceno et al. 2016). The measurements of the intracellular levels of ATP were performed using a luciferase assay kit (from Sigma-Aldrich) as described (Alencar, Girard et al. 2020). For assessing O_2_ consumption, the parasites were subjected to starvation by incubation in PBS for 16 h at 28 °C. After this period of nutritional stress, the parasites were washed twice in mitochondrial respiratory chain (MRC) buffer (125 mM sucrose, 65 mM KCl, 10 mM HEPES-KOH, 1 mM MgCl_2_, 2 mM K_2_HPO_4_, pH 7.2) and suspended in the same buffer at a density of 1 x 10^9^ parasite mL^-1^. Then, 100 µL of this cell suspension (1 x 10^8^ parasites) was diluted to 5 x 10^7^ parasites mL^-1^ in MRC containing (or not, as a control) 5 mM Asn, Asp, or Pro (positive control for respiration). The parasites were incubated for 30 min at 28 °C and then added to the high-resolution oxygraph chamber (OROBOROS, Oxygraph-2k, Innsbruck, AU) containing MRC buffer supplemented with the respective metabolite (5 mM Asn, Asp, or Pro) or not, in the case of the negative control, in a final volume of 2 mL (2.5 x 10^7^ mL^-1^). The O_2_ consumption rates measured in this condition were recorded as routine respiration. To measure the respiration uncoupled from ATP synthesis (Leak respiration) and the maximum electron transfer system capacity (ET-capacity), 0.5 µg mL^-1^ oligomycin A and 0.5 µM FCCP were sequentially added to the oxygraphy chamber, and the O_2_ consumption was recorded after each addition. The concentrations of oligomycin A and FCCP used were determined before the experiment through titrations (sequential additions of 0.1 µg mL^-1^ for oligomycin and 0.1 µM for FCCP) using the positive control (parasites recovered in 5 mM Pro) (Alencar, Girard et al. 2020). Data were recorded and processed using DatLab 7 software.

### Mitochondrial inner membrane potential (ΔΨmt) assessment

Exponentially proliferating parasites were starved and washed as described in “O_2_ consumption”. In duplicate, 2.5 x 10^7^ parasites were recovered in MRC buffer, MRC buffer supplemented with 5 mM Pro, His, or Asn, or Asp for 30 min at 28 °C. After 10 min of this incubation, one of the tubes from each condition was added 5 µM FCCP. Then, parasites were incubated with 125 nM tetramethylrhodamine ethyl ester (TMRE) (Invitrogen) for 20 mins at 28 °C and washed. Changes in the fluorescence of cells labeled with TMRE were analyzed by flow cytometry. Parasites were analyzed in an FL2-A/PE-A detector of a BD Accuri C6 Plus flow cytometer using FlowJo 10.8.1 software. The change in ΔΨ_mt_ was determined as a ratio between coupled and uncoupled (elicited by FCCP) states.

### ^1^H-NMR analysis of the exometabolome

Exponentially proliferating epimastigotes were nutritionally stressed as described in “O_2_ consumption” for the depletion of endogenous metabolites. Then, the parasites were centrifuged and resuspended in 1 mL PBS supplemented with 2 g L^-1^ NaHCO_3_ (1 x 10^8^ cells) and 5 mM Asn or Asp. The parasites were incubated for 6 h at 28 °C under agitation. After this incubation, the parasites were centrifuged, the supernatant was transferred to another tube, and 50 µL of 10 mM maleate in D_2_O was added as an internal control. ^1^H-NMR spectra were acquired at 500.19 MHz on a Bruker Avance III 500 HD spectrometer with a 5 mm cryoprobe Prodigy. Measurements were recorded at 25 °C. Acquisition conditions were as follows: 90° flip angle, 5,000 Hz spectral width, and 9.3 sec total recycle time. Measurements were performed with 64 scans for a total time close to 10 min 30 s. Resonances of the obtained spectra were integrated, and metabolite concentrations were calculated using the ERETIC2 NMR quantification Bruker program.

## Results

### Asparagine transport characterization

To initiate the characterization of Asn uptake, the time course of Asn uptake was assessed in epimastigotes at a 5 mM concentration of substrate (a presumably saturating concentration) with 10 µCi of l-[^14^C(U)]-Asn in PBS at different times (0 to 120 min). The obtained data were reliably fitted to an exponential association function (r^2^ = 0.92) (Figure 1A), as expected for the uptake of metabolites mediated by a saturable, protein-mediated transport system (Hoare 2004). To measure the initial transport velocities (*V*_0_), a time window must be established in which substrate incorporation over time can be assumed to be roughly linear. For this, data corresponding to the Asn uptake at different time-windows from the beginning of the assay were used to fit linear functions. We selected the maximal time-interval for which we could obtain a linear fitting with r^2^>0.9, which resulted in 5 min (r^2^ = 0.94) (inset graph in Figure 1A). Based on this result, all other experiments (except otherwise stated) were performed using a more conservative time-window (2 min) for measuring the initial Asn uptake velocity. Kinetic parameters were assessed by analyzing *V*_0_ of Asn uptake as a function of Asn extracellular concentration (0.05 to 5 mM). The classical Michaelis-Menten hyperbolic function was used to fit the experimentally obtained data. From the adjusted function, values for *K*_M_^app^ and *V*_max_^app^ (0.83 ± 0.11 mM and 1.43 ± 0.06 nmol Asn 2 x 10^7^ cells^-1^ min^-1^, respectively) were obtained (Figure 1B).

**Figure 1:**
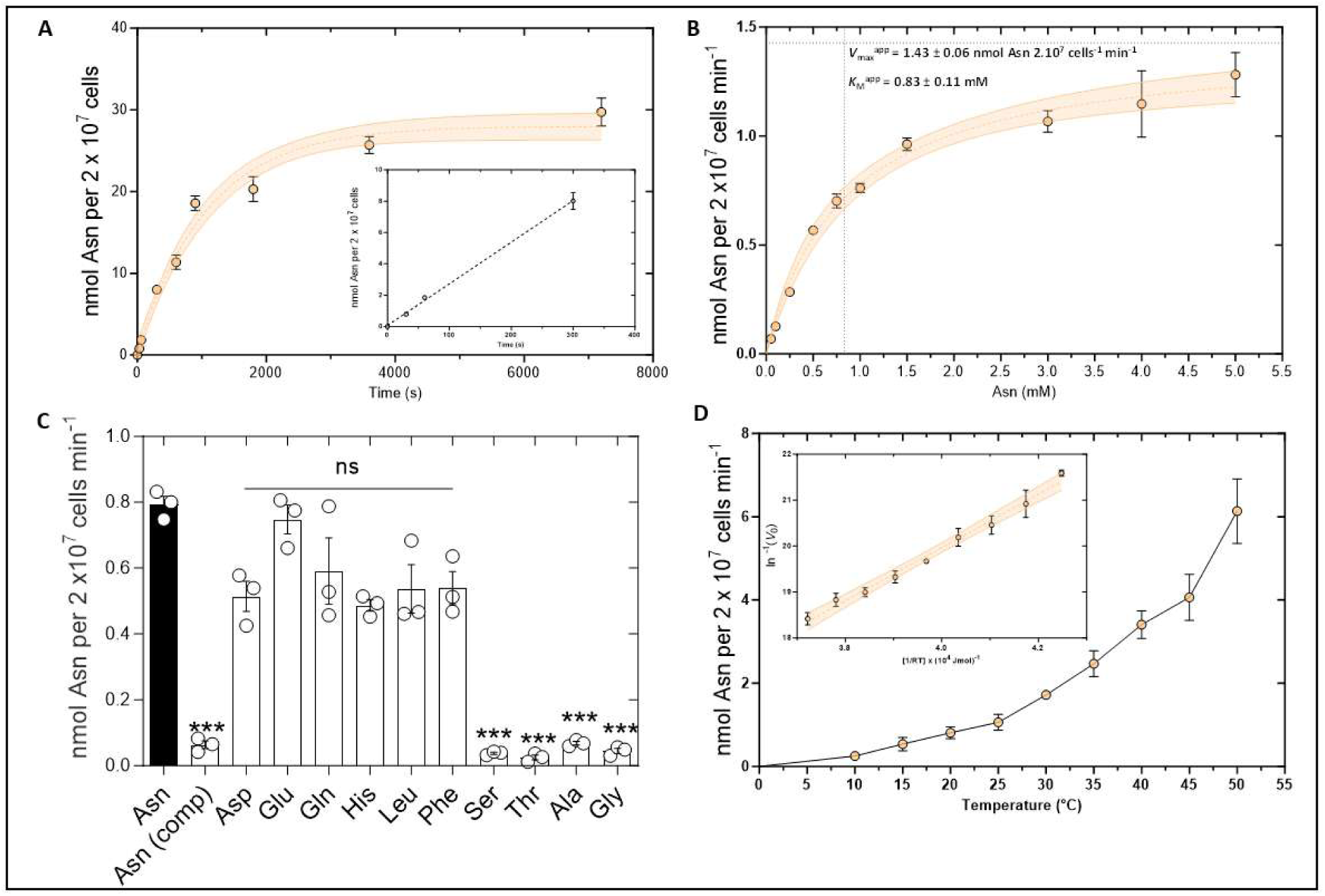
A) Time course of the Asn transport. The inset shows that Asn uptake is near-linear up to 5 min. B) Initial Asn transport velocities (*V*_0_) were represented as a function of Asn concentrations. Michaelis-Menten hyperbolic function obtained by fitting to experimental data were used to determine the *K*_M_ and *V*_max_ of the uptake system. C) Different amino acids were tested as potential competitors of the Asn transport system. D) The effect of temperature on *V*_max_ of Asn transport was analyzed between 10 and 50 °C. This interval was used to plot the Arrhenius graph to calculate the activation energy (graphic inset). Data were analyzed using a one-way ANOVA. Differences were considered significant when *P* < 0.05 (*** *P* < 0.0002).

To investigate the specificity of this transport system, a competition assay with other amino acids was conducted, using a concentration corresponding to 10x *K*_M_ of the competing amino acid. Interestingly, Ser, Thr, Ala, and glycine (Gly), which are neither structural analogs nor possess Asn-like physicochemical characteristics, showed significant inhibition of Asn transport (Figure 1C). These results indicate that Asn is transported through the same system as these other amino acids (Girard, Crispim et al. 2018, Alencar, Girard et al. 2025).

The variation of *V*_0_ with temperature, and the derived thermodynamic parameter, activation energy (*E*_a_), can be used as a fingerprint of a transport system. The *V*_max_ of the Asn transport activity as a function of temperature consistently increased within a range from 10 °C to 50 °C (Figure 1D), showing a coefficient *Q*_10_ of 2.33 and an *E*_a_ (obtained using the Arrhenius equation) of 58 ± 3 kJ mol^-1^ (Figure 1D, inset).

As most of the amino acid transporters described so far in trypanosomatids are active, we assessed this possibility for the Asn transport system in *T. cruzi*, and in case of confirmation, which would be the energy source driving this process. The *V*_max_ for Asn was measured in parasites pre-incubated for 30 min with oligomycin (to induce a decrease in intracellular ATP levels (Manchola, Rapado et al. 2016, Alencar, Girard et al. 2025)) or not pre-incubated (time 0 as a control), to assess if this ATP synthase inhibitor has an off-target effect on the Asn transport system. Asn uptake decreased only in parasites pre-incubated with Oligomycin A for 30 min (Figure 2A), showing the requirement of intracellular ATP for this process. This effect was reverted by supplementing the Oligomycin A-treated parasites with 3 mM glucose, capable of providing ATP through the classical glycolytic substrate-level phosphorylation, confirming that Asn transport is ATP-dependent (Figure 2A). Active transport of metabolites can involve the direct use of ATP for the transport process (primary active transport), or the use of other energy sources (such as ion gradients) that are ATP-dependent (secondary active transport). As most active amino acid transporters in *T. cruzi* are plasma membrane H^+^ gradient-dependent (Alencar, Girard et al. 2025), it was investigated whether this is the case for the Asn transport system. The uptake of Asn was assessed in the presence of 0.5 µM FCCP, an ionophore that disrupts the H^+^ gradient across all the cellular membranes. FCCP treatment decreased the Asn uptake by approximately half (Figure 2A). The disruption of the H^+^ gradient across the inner mitochondrial membrane collapses the electrochemical potential (ΔΨmt) and therefore induces the reverse activity of ATP synthase, decreasing the intracellular levels of ATP. To separate the effects of disrupting the plasma membrane H^+^ gradient and the induction of the ATPase activity of the mitochondrial ATP synthase, the same experiment was conducted in the presence of oligomycin A. The fact that oligomycin A did not affect the diminished uptake of Asn in the presence of FCCP clearly signaled that Asn uptake is energized by the plasma membrane H^+^ gradient (Figure 2A).

**Figure 2:**
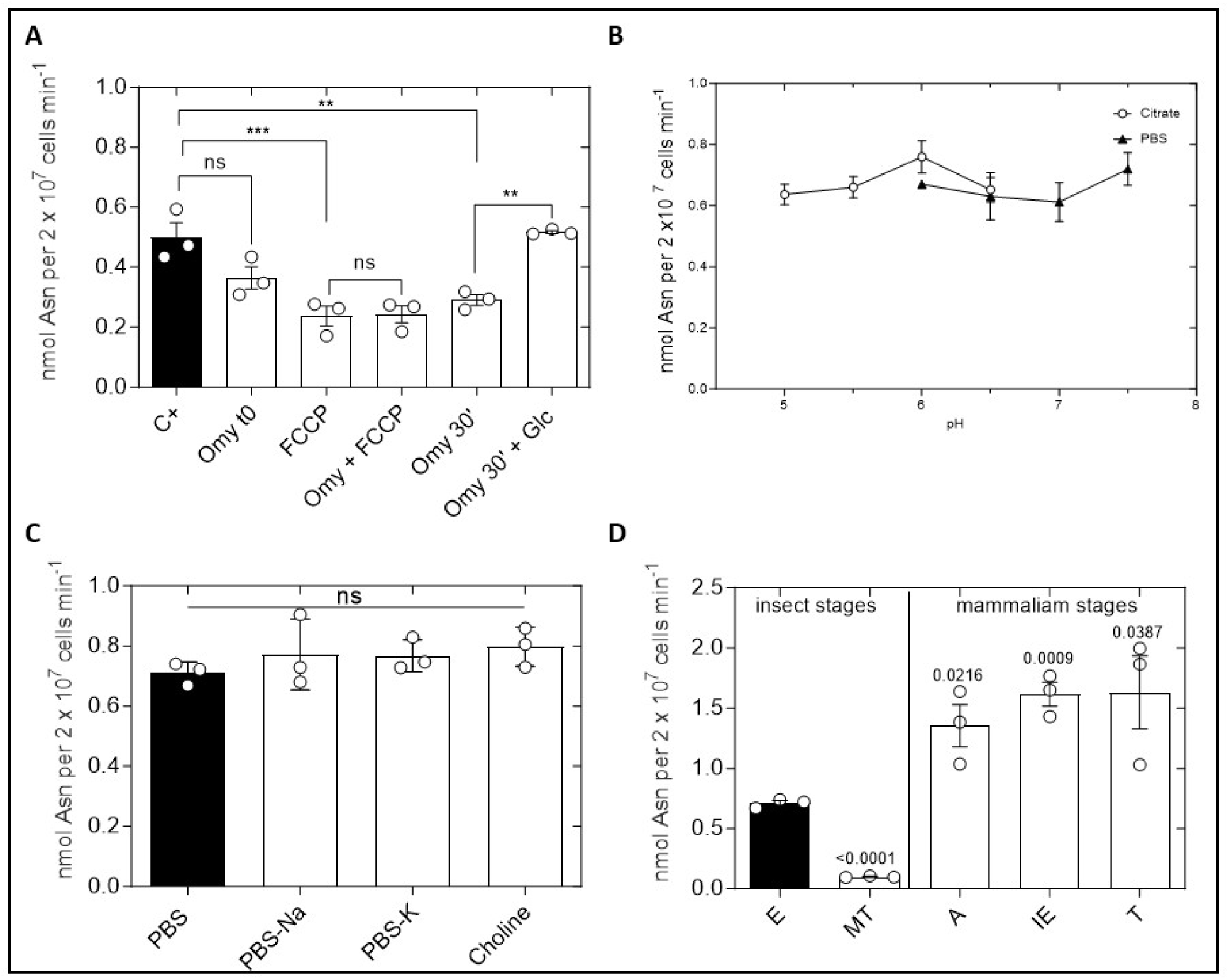
A) H^+^ gradient and ATP dependence of Asn uptake were evaluated in the presence of FCCP ionophore and oligomycin A (Omy 30’), respectively. FCCP can also lead to ATP depletion for reestablishing the mitochondrial H^+^ gradient. Therefore, the Asn transport was assayed with FCCP in the presence (Omy + FCCP) and absence of Omy. In addition, to control for off-target transport inhibition of Asn by Omy, it was added without pre-incubation (Omy t0). The ATP reduction in the presence of Omy after 30’ (Omy 30’) was recovered by adding 3 mM glucose (Glc). B) Asn transport activities were measured in a pH range using citrate (pH 5 to 6.5) and PBS (pH 6 to 7.5) buffers. C) Effect of buffer without any cations (choline) and conventional PBS used in all experiments. D) Asn uptake in different life cycle stages of *T. cruzi*: A (amastigotes), IE (intracellular epimastigotes), MT (metacyclic trypomastigotes), and T (trypomastigotes). Statistical analyzes were performed using Student’s t-test (significantly different when P < 0.05).

The dependence of Asn uptake on the extracellular concentration of H^+^ and of monovalent cations was also examined. Asn transport activity remained essentially unchanged over the pH range from 5.0 to 7.5 (Figure 2B), and replacing Na^+^ and K^+^ by choline did not significantly affect the uptake velocity (Figure 2C), indicating that the system does not require either of these cations as co-substrates.

Finally, Asn transport was assessed across the different life-cycle stages of *T. cruzi*. Remarkably, the higher Asn transport activities were recorded for the stages present in the mammalian host. The metacyclic trypomastigotes were the forms that showed lower activity (Figure 2D).

### Asparagine as an energy source

To assess whether Asn can sustain cell survival and energy metabolism in the absence of other carbon sources, epimastigotes were incubated in PBS alone or in PBS supplemented with 5 mM Asn, Asp, or Pro for 24 and 48 h, using Pro as a positive control given its well-established role as an energy source in *T. cruzi*. Cell viability, determined by using the MTT assay as a proxy, was significantly higher in Asn-supplemented parasites than in those maintained in PBS alone at both time points, reaching the same levels as the Pro-supplemented control (Fig. 3A, B). In contrast, Asp did not increase viability above the PBS control at either time point, and was significantly less effective than Asn at 48 h (Fig. 3B). Intracellular ATP content followed the same pattern (Fig. 3C, D). Asp raised ATP above the PBS control only at 48 h, and even then remained below the Asn and Pro control (Fig. 3D).

**Figure 3:**
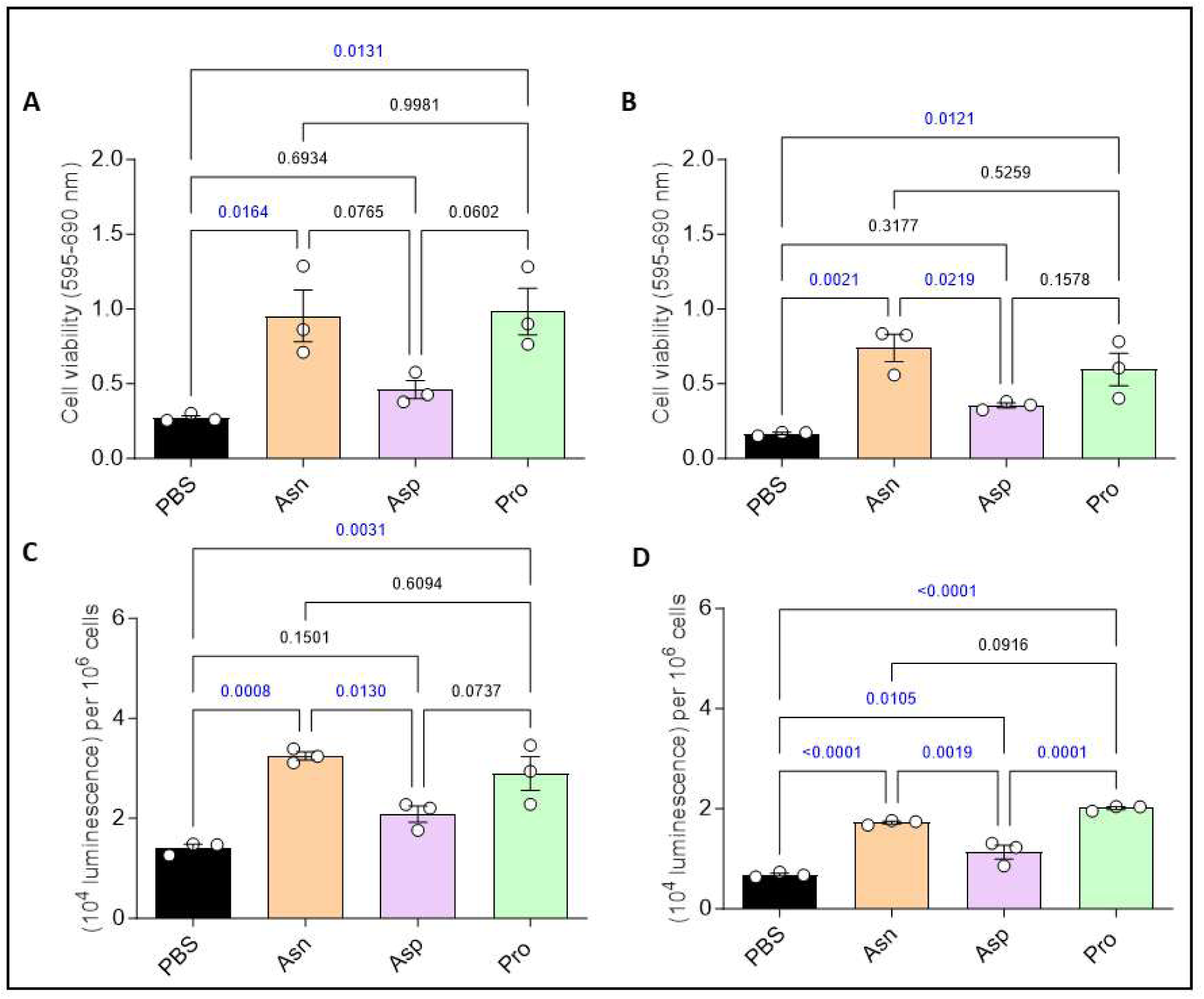
Epimastigote forms were incubated with 5 mM Asn, Asp, or Pro, or without exogenous carbon sources (PBS), for 24 (panels A and C) and 48 h (panels B and D). A and B) Cell viability was measured by MTT assay. C and D) Intracellular ATP levels were also analyzed using the luciferase assay kit in parasites subjected to the same treatments. Data were analyzed using ANOVA with Dunnett’s multiple comparison post-test. The significant P value (P <0.05) are shown in blue.

According to the information available from the *T. cruzi* genome, the only known catabolic pathway for Asn produces Asp (Canepa, Bouvier et al. 2005). In turn, Glu and oxaloacetate (OAA) can be produced from Asp and α-ketoglutarate (α-KG) by the enzyme aspartate aminotransferase. The OAA can participate in energy transduction through the tricarboxylic acid (TCA) cycle. The Glu can be converted back into α-KG through another transamination reaction or through an oxidative deamination by a glutamate dehydrogenase; its carbons can be subsequently oxidized in the TCA cycle, and the released reducing power can be used for oxidative phosphorylation (OxPhos) (Sylvester and Krassner 1976, Cazzulo, Juan et al. 1977). To assess the feasibility of these pathways, the Asn-dependent O_2_ consumption and ΔΨ_mt_ establishment were measured. The physiological respiration rates in intact cells (Routine) were measured in parasites under nutritional stress or recovered with 5 mM Asn. After that, Oligomycin A was titrated to determine the non-OxPhos-related respiration rate (Leak). Subsequently, the maximum capacity of the electron transfer system (ET-capacity) was measured through titration with a protonophore (FCCP). Asn stimulated the routine respiration rate (Figure 4D) and ET-capacity (Figure 4F) like the positive control (Pro), and was significantly higher than that of the parasites not recovered from nutritional stress (Figures 4 A, B, D, and F). However, the routine respiration and ET-capacity in the presence of Asp were not different from those of the non-recovered parasites (Figure 4C). As expected, Leak respiration is similar for all conditions, as this rate refers to the O_2_ consumption remaining after ATP synthase inhibition (Figure 4E) (Alencar, Girard et al. 2020).

**Figure 4:**
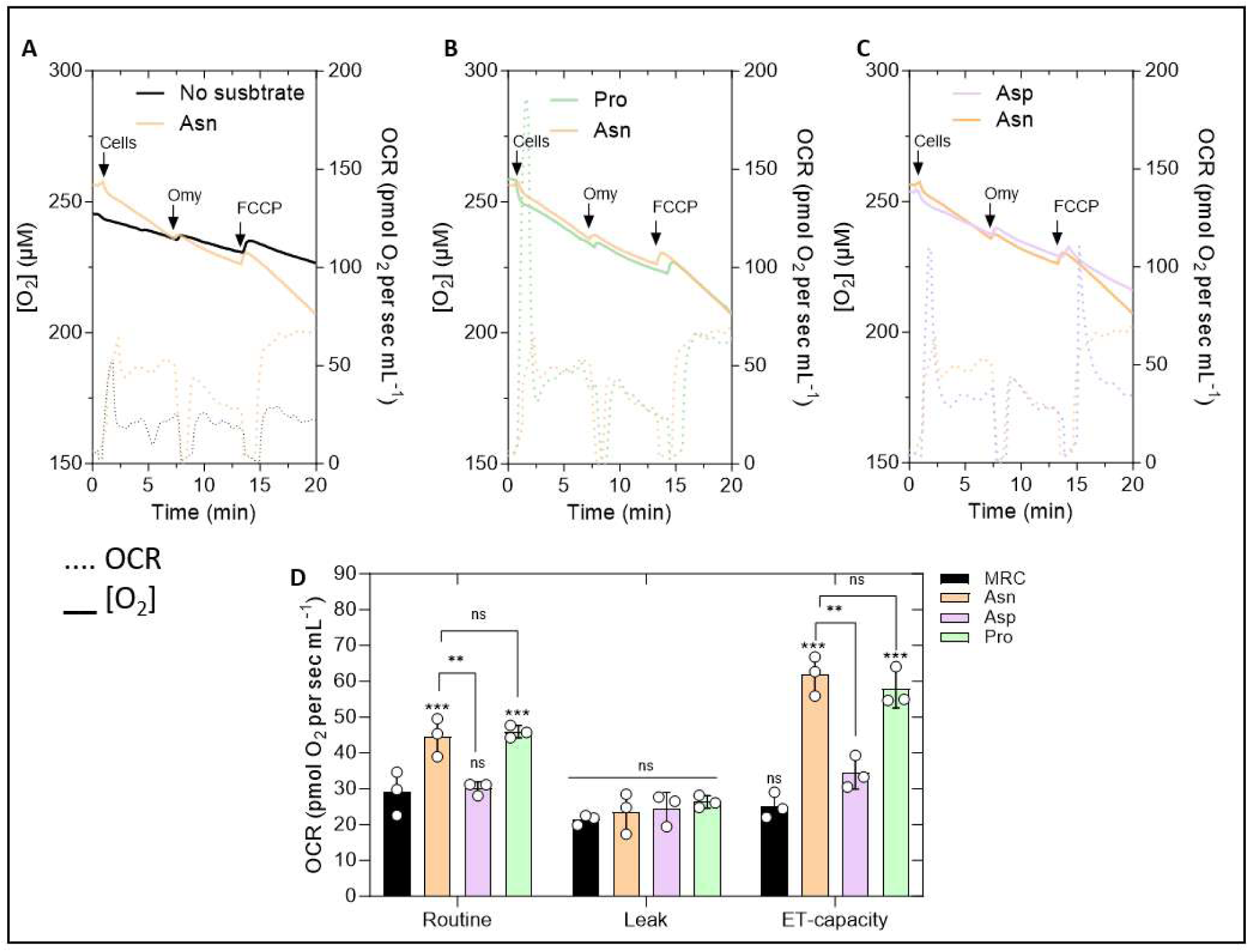
O_2_ consumption rates in epimastigotes (2.5 x 10^7^ cells per mL) incubated with 5 mM Asn were compared with A) incubation without exogenous carbons sources, B) incubation with 5 mM Pro, and C) incubation with 5 mM Asp. D) Initial respiratory rates (Routine) were measured. After adding Oligomycin A, Leak values were measured. Also, ET-capacity was measured after the addition of FCCP. The solid line represents the O_2_ concentration (µM), and the dashed line represents the O_2_ consumption rate (OCR). One-way ANOVA test followed by a Tukey’s posttest was used for statistical analysis to compare the values to the non-recovered condition ** *P* < 0.0041; *** *P* < 0.0003).

Based on these observations, we were interested in measuring specifically the capacity of Asn to build up ΔΨ_mt_. Parasites were incubated in the same conditions described for the oxygen consumption measurements, and their ability to restore the ΔΨ_mt_ after their metabolic collapse due to the starvation. Measurements were made using the fluorescent probe TMRE, and for all conditions, after measurements, parasites were treated with FCCP to record the basal non-ΔΨ_mt_-dependent fluorescence. The degree of recovery of ΔΨ_mt_ was calculated based on the ratio of the fluorescence before and after FCCP treatment under each condition. After nutritional stress, the ΔΨmt of epimastigotes was reestablished in the presence of Asn, Pro, and Asp. Consistent with the observations made for the ability of these metabolites to keep the parasites alive after a severe metabolic stress, to keep the levels of intracellular ATP levels, and to trigger O_2_ consumption, the recovery of ΔΨ_mt_ with Asn was as efficient as with Pro and happened at a lesser extent with Asp (Figure 5).

**Figure 5:**
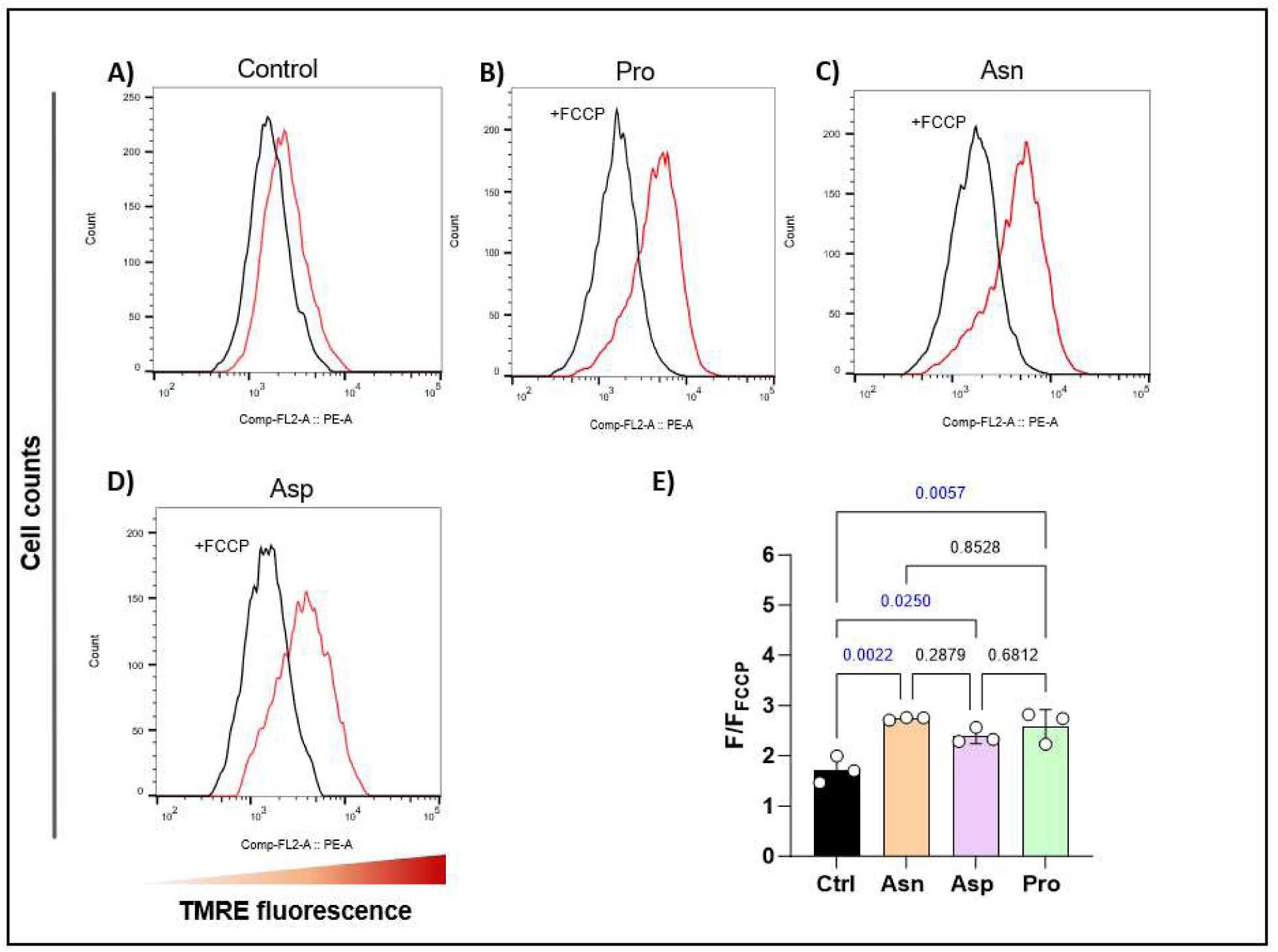
ΔΨ_mt_ of epimastigotes was evaluated by flow cytometry, showing fluorescence when incubated with TMRE after nutritional stress and recovery, or not. A) negative control (without exogenous carbon source), B) 5 mM Pro, C) 5 mM Asn, D) 5 mM Asp. “+FCCP” indicates the change in fluorescence after adding the uncoupling agent. E) The fluorescence ratios between the coupled and uncoupled states of the parasites in each condition were compared against the control (Ctrl) and analyzed using one-way ANOVA and Tukey’s posttest. The significant P value (P <0.05) are depicted in blue font.

Based on the observation that Asn was a more effective substrate than Asp for maintaining viability, bioenergetic output (O₂ consumption, ATP production), and ΔΨ_mt_, it was hypothesized that their catabolic fluxes are different. This can be evidenced through the measurement of their end-product fluxes. To test this hypothesis, an exometabolomic analysis under Asn or Asp were performed. Excreted metabolites were identified and quantified by ¹H-NMR spectroscopy. Succinate was a minor product under all conditions (Figure 6A), while acetate was a main excretory product, including control conditions with parasites without exogenous carbon sources (PBS), indicating a basal oxidation of internal carbon sources (Figure 6B). Epimastigotes incubated with Asn excreted mainly Ala that was not detected in the control and parasites incubated with Asp (Figure 6C). In general, Asp showed a profile very similar to the PBS control, incubated in the absence of exogenous carbon/energy sources (Figure 6). Taken together, these results point to a much slower metabolism of Asp when compared to that of Asn.

**Figure 6:**
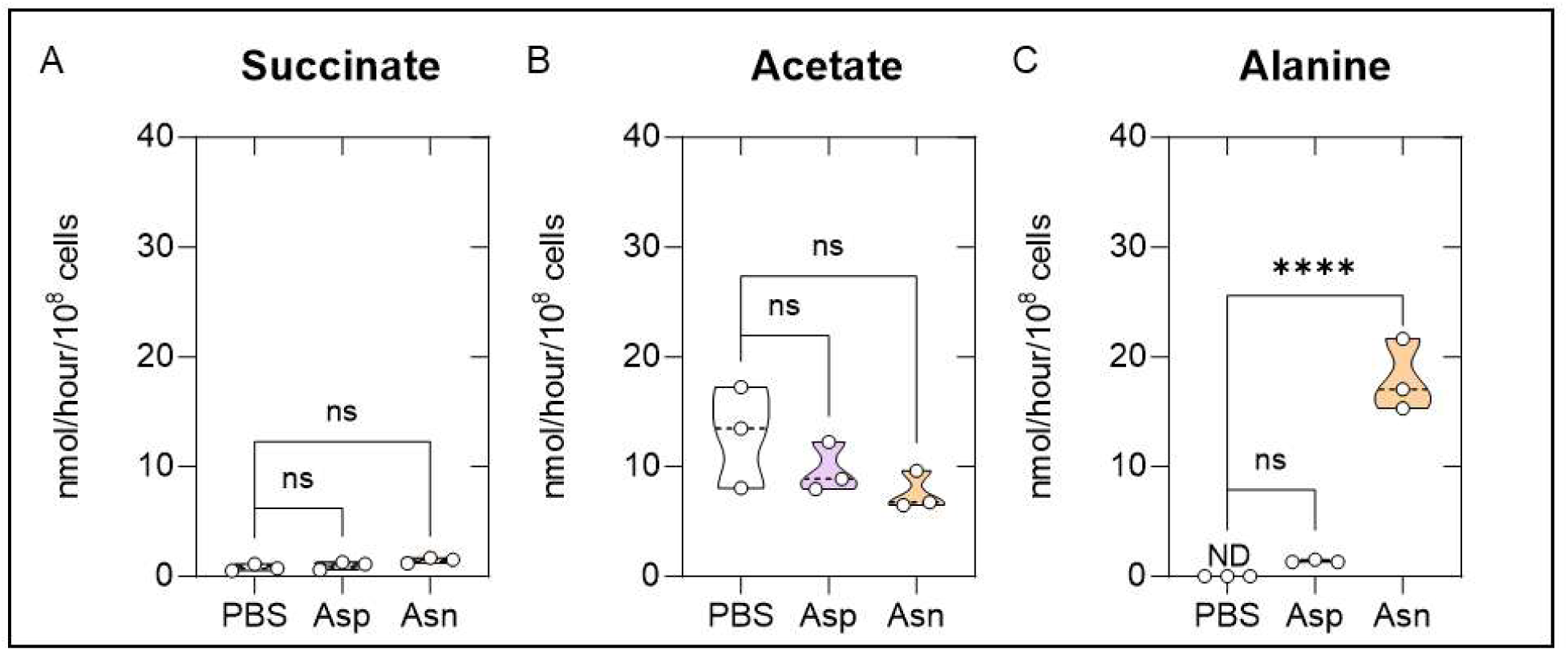
Quantitative analysis by ^1^H-NMR spectrometry of A) succinate, B) acetate, and C) alanine end-products excreted by epimastigotes incubated in the presence of 5 mM Asp or 5 mM Asn or without exogenous carbons sources (PBS).. ND means not detected. One-way ANOVA test followed by a Dunnett’s posttest was used for statistical analysis (**** *P* < 0.0001).

## Discussion

In this study we show, for the first time in any trypanosomatid, that Asn is taken up by *T. cruzi* through an active, high-capacity transport system energized by the plasma membrane H^+^ gradient, and that, once internalized, it is far more than a building block for protein synthesis: it sustains cell viability under severe nutritional stress, maintains intracellular ATP levels, stimulates mitochondrial O_2_ consumption and restores the mitochondrial inner membrane potential (ΔΨ_mt_) after starvation-induced metabolic collapse, in all cases as efficiently as Pro, one of the best-established bioenergetic substrates of this parasite. Strikingly, Asn outperformed its non-amidated counterpart Asp in every one of these parameters, and its catabolism yielded an exclusively excreted end-product, Ala. In the sections that follow, we first discuss the properties of the transport system and its developmental regulation, then the bioenergetic performance of Asn, and finally the mechanistic basis of its superiority over Asp, which we attribute to its far more efficient entry into the cell, and the catabolic routing that may account for the Asn-specific excretion of Ala.

The Asn uptake system characterized here in live cells displays a *K*_M_^app^ (0.83 ± 0.11 mM) in the same range as that reported for leucine (Manchola, Rapado et al. 2016) and a *V*_max_^app^ (1.43 ± 0.06 nmol Asn 2 x 10^7^ cells^-1^ min^-1^) among the highest described for any amino acid in *T. cruzi*, comparable only to that of Ala (Girard, Crispim et al. 2018). The combination of high capacity and comparatively low affinity is the kinetic signature expected of a system devoted to the bulk acquisition of an abundant extracellular nutrient rather than to its scavenging at trace concentrations, and it is fully consistent with the rapid depletion of Asn from the culture medium by proliferating epimastigotes (Faria, Eufrasio et al. 2025).

Asn uptake was significantly inhibited by Ala, Ser, Thr, and Gly, which are neither structural analogues of Asn nor share its physicochemical properties, pointing to a single, low-specificity system shared by all of them. This agrees with the previous observation that Ala transport is inhibited by Ser, Thr, and Gly, and that Ser, Thr, and Gly share a common permease, with Ser acting as the strongest competitor and cysteine as a weaker one (Girard, Crispim et al. 2018, Alencar, Girard et al. 2025). Notably, Asp did not compete for Asn uptake even though Asp transport is itself inhibited by Ser (Canepa, Bouvier et al. 2005), indicating that Asn and Asp enter the parasite through distinct, at most partially overlapping routes, an observation that becomes central to the bioenergetic comparison discussed below. Transport systems accepting both small neutral amino acids and amides are not unprecedented: the Ala/Gly cation symporter of the halotolerant cyanobacterium *Aphanothece halophytica* is inhibited by Asn and Gln (Bualuang and Incharoensakdi 2015), and in tumour cells Asn behaves as an exchange factor that drives Ser uptake (Wang, Gong et al. 2024), a functional coupling between the two amino acids strikingly reminiscent of the one described here.

Because *T. cruzi* is exposed to the thermal fluctuations of a vector that does not regulate its own temperature (Guarneri, Lazzari et al. 2003) and to an abrupt shift to 37 °C on entering the mammalian host (Jimenez 2014), the thermal behavior of its permeases is physiologically meaningful. Asn uptake increased monotonically between 10 and 50 °C, with a *Q*_10_ of 2.33 and an *E*_a_ of 58 ± 3 kJ mol^-1^, values closely matching those of Ala transport (*Q*_10_ = 2.47; *E*_a_ = 66 ± 9 kJ mol^-1^) and indicating that the system remains structurally stable and functional well above any temperature the parasite actually encounters. Its energization follows the pattern of most amino acid permeases described so far in this parasite, His being the only documented exception (Barison, Damasceno et al. 2016): FCCP halved Asn uptake, and this inhibition was not relieved by oligomycin A, which excludes a contribution of the reverse, ATP-hydrolysing activity of the mitochondrial ATP synthase and identifies the plasma membrane H^+^ gradient as the driving force. Unlike Ala transport, which is impaired at pH 6.0 and 6.5 (Girard, Crispim et al. 2018), Asn uptake was essentially pH-independent across the range tested. This difference may reflect the operation of more than one permease able to accept Asn and, in functional terms, it endows the parasite with the ability to take up Asn across the whole range of pH values it encounters along the triatomine digestive tract and inside the host cell (Melo, Guarneri et al. 2020).

Asn uptake was also developmentally regulated. Metacyclic trypomastigotes, the non-replicative form that awaits transmission in the hindgut, showed the lowest activity, in line with the general metabolism of this stage, whereas the three mammalian-stage forms displayed approximately twice the epimastigote activity. Part of this increase is thermodynamically expected, since the mammalian forms were assayed at their physiological temperature (37 °C) and the measured values agree well with those predicted from the *Q*_10_ determined here; this physical constraint, however, does not detract from the physiological consequence, namely that intracellular parasites do import Asn at a higher rate, nor does it exclude a concomitant regulation of transporter abundance, which remains to be tested. Notably, this profile coincides with the reported steady-state transcript levels of *T. cruzi* asparaginase, also higher in the mammalian stages (Minning, Weatherly et al. 2009). The concurrence of increased substrate uptake and increased expression of a key catabolic enzyme suggests a coordinated, stage-associated upregulation of Asn metabolism upon host cell entry, consistent with the elevated energy demand of intracellular replication and with the restricted glucose availability of the host cell cytoplasm (Silber, Tonelli et al. 2009). In this scenario, Asn acquisition would place the parasite in direct competition with the transporters and enzymes of the host cell for a nutrient that the host cell itself requires.

Once internalized, Asn maintained parasite viability and intracellular ATP levels, restored ΔΨ_mt,_ and stimulated both routine respiration and the maximal electron transfer capacity as efficiently as Pro (Paes, Suárez Mantilla et al. 2013, Mantilla, Paes et al. 2015), while Leak respiration remained unchanged, as expected for a rate measured after ATP synthase inhibition. Together, these data show that the carbon skeleton of Asn is oxidized in the mitochondrion and that the reducing equivalents thereby generated are used to fuel ATP synthesis through OxPhos. In every one of these assays Asp performed less efficiently than Asn; for routine respiration and ET-capacity, Asp-supplied parasites were in fact indistinguishable from starved cells.

The exometabolome provides the key to this difference. Succinate and acetate, long recognized as the principal end-products of carbon catabolism in *T. cruzi* epimastigotes (Cannata and Cazzulo 1984), were excreted under all conditions, acetate even in the absence of an exogenous substrate, which reflects the basal oxidation of internal reserves. Ala, by contrast, was excreted exclusively by Asn-supplied parasites and was undetectable in both Asp-supplied and starved cells. More generally, the excretion profile of Asp-incubated parasites was almost superimposable on that of the substrate-free control, indicating that Asp was barely metabolized under our experimental conditions. Ala excretion is therefore a specific signature of Asn catabolism and not a generic feature of the catabolism of a four-carbon dicarboxylic amino acid.

The efficiency of Asn catabolism over Asp is parsimoniously explained by transport. The two catabolic routes differ only in the uptake kinetics and, in the case of Asn, in one additional intracellular enzymatic step. Since an extra step can only slow a pathway and never accelerate it, the difference must originate upstream of the shared metabolic core. At the neutral pH used in our assays, Asp is transported about 210-fold more slowly than Asn (0.0068 versus 1.43 nmol 2 x 10^7^ cells^-1^ min^-1^) (Canepa, Bouvier et al. 2005), and the catalytic efficiencies of the two systems differ by roughly one order of magnitude (*V*_max_^app^/*K*_M_^app^ = 1.72 for Asn versus 0.21 for Asp). When both amino acids are supplied at a saturating concentration (5 mM), the intracellular flux of Asn is therefore expected to be far higher, and this difference alone accounts for the lower viability, ATP levels and respiration recovery of Asp-supplied parasites, as well as for their excretion profile, which was almost indistinguishable from that of the PBS control.

The exclusive excretion of Ala by Asn-supplied parasites is a separate matter, and two explanations can account for it; our data do not discriminate between them. The first invokes no pathway other than the canonical one and follows from nitrogen management. Asparaginase releases one molecule of NH₃ per molecule of Asn (step 26, Figure 7), a burden that is absent when Asp is the substrate. The Glu generated by ASAT (step 21) can then be recycled to α-KG either by oxidative deamination through GDH (step 22), which liberates a second NH₃, or by transamination through ALAT (steps 23 and 25), which transfers the amino group to pyruvate and yields Ala. Preferential routing of the Glu pool through ALAT rather than GDH would therefore halve the ammonia released per molecule of Asn oxidized, exporting the excess nitrogen as a neutral amino acid rather than as a base. On this view, Ala excretion is not the signature of a distinct catabolic pathway but of a shift in nitrogen-disposal strategy imposed by the amide group itself. It also provides a functional rationale for the co-occurrence of GDH and ALAT in the trypanosomatid mitochondrion, which has usually been interpreted as a catabolic-versus-anabolic division of labour; the two interpretations are not incompatible.

**Figure 7:**
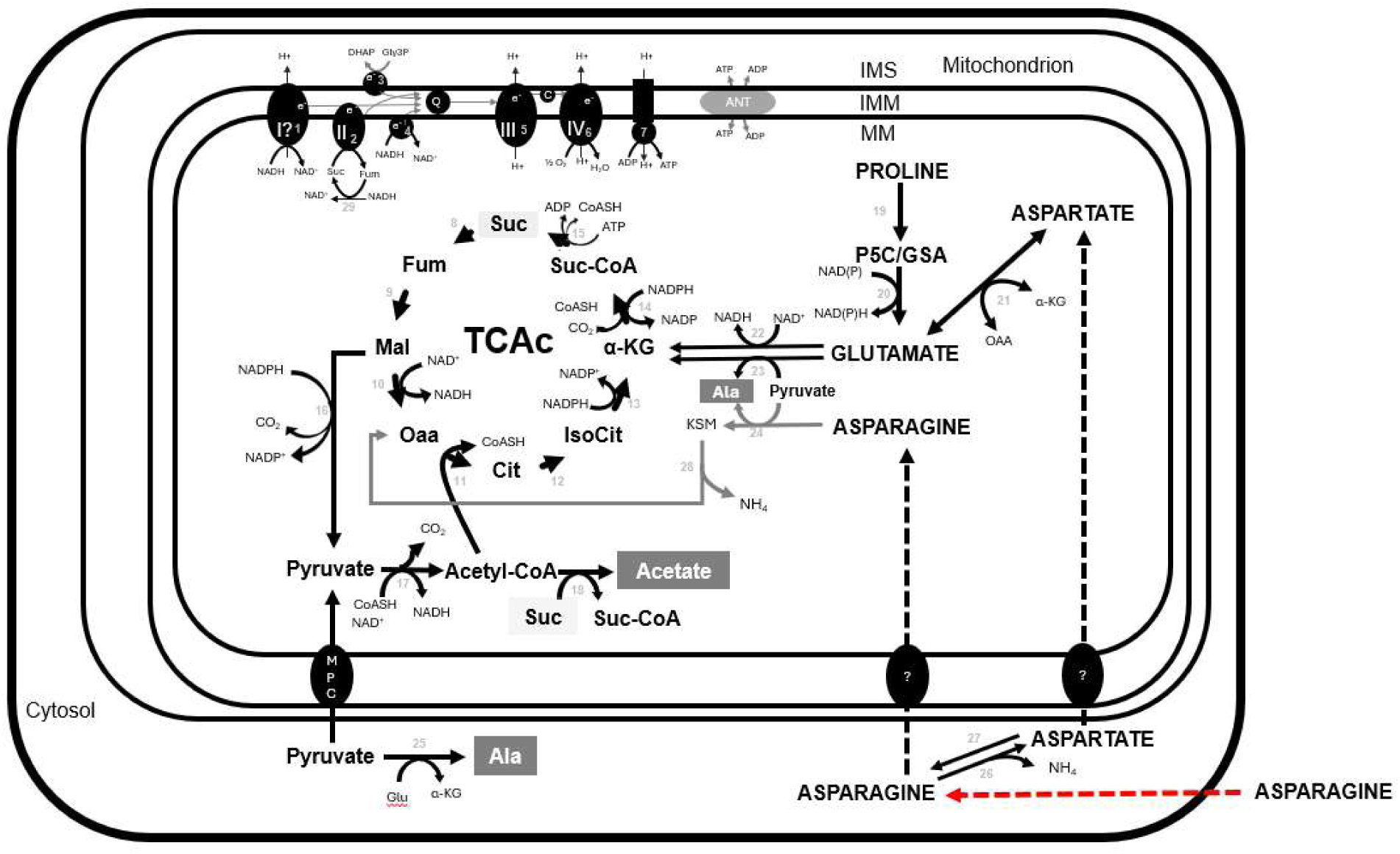
Schematic representation of the contribution of asparagine to the metabolism of epimastigote forms of *T. cruzi*. The gray arrow represents a putative step for direct alanine production from asparagine, and dotted arrows indicate transport systems. The cytosolic and mitochondrial compartments and the TCA cycle are indicated. IMS, mitochondrial intermembrane space; IMM, inner mitochondrial membrane; MM, mitochondrial matrix. Gray shading indicates the end products. Numbers indicate enzymatic steps. 1. NADH:ubiquinone oxidoreductase (respiratory chain complex I; the proton-pumping stoichiometry of this complex in trypanosomatids remains a matter of debate); 2. succinate dehydrogenase (respiratory chain complex II); 3. mitochondrial glycerol-3-phosphate dehydrogenase; 4. Putative rotenone-insensitive NADH dehydrogenase (NDH2); 5. ubiquinol-cytochrome c oxidoreductase (respiratory chain complex III); 6. FoF1-ATP synthase; 7. cytochrome c oxidase (respiratory chain complex IV); 8. mitochondrial NADH-dependent fumarate reductase; 9. mitochondrial fumarase; 10. mitochondrial malate dehydrogenase; 11. citrate synthase; 12. aconitase; 13. isocitrate dehydrogenase; 14. α-ketoglutarate dehydrogenase; 15. succinyl-CoA synthetase (ATP-forming); 16. mitochondrial malic enzyme; 17. pyruvate dehydrogenase complex; 18. acetate:succinate CoA-transferase; 19. proline dehydrogenase; 20. pyrroline-5-carboxylate dehydrogenase; 21. aspartate aminotransferase; 22. glutamate dehydrogenase; 23. alanine aminotransferase; 24. asparagine-oxo-acid aminotransferase; 25. alanine aminotransferase; 26. asparaginase; 27. asparagine synthetase; 28. ω-amidase; 29. NADH-dependent fumarate reductase; MPC, mitochondrial pyruvate carrier. Abbreviations: CoASH, coenzyme A; CIT, citrate; IsoCIT, isocitrate; α-KG, α-ketoglutarate; SUC-CoA, succinyl-CoA; SUC, succinate; FUM, fumarate; MAL, malate; OAA, oxaloacetate; KSM, α-ketosuccinamate.

The second explanation invokes an additional, Asp-independent route that is well documented in other organisms. In it, Asn is transaminated by an Asn-oxo-acid aminotransferase (EC 2.6.1.14) to α-ketosuccinamate (KSM), which ω-amidase (EC 3.5.1.3) then irreversibly hydrolyses to OAA and NH₃ (steps 24 and 28, Figure 7). When pyruvate serves as the amino-group acceptor, the products are KSM and Ala. Searches of TriTrypDB retrieve a putative ω-amidase gene (TcCLB.510039.40), but no annotated Asn-oxo-acid aminotransferase, and to our knowledge no such activity has been evidenced in any trypanosomatid. The absence of an annotated gene is not by itself decisive, since *T. cruzi* aminotransferases are notoriously promiscuous (Berger, Wilson et al. 2001, Marciano, Llorente et al. 2008, Marciano, Maugeri et al. 2009, Manchola, Silber et al. 2018), but the presence of ω-amidase candidates is not evidence either, and this route must therefore be regarded as hypothetical.

Distinguishing between these two routes to Ala will require direct experimentation: ¹³C labelling of the Asn carbon skeleton, to establish whether the intracellular Asp pool is an obligatory intermediate; loss-of-function of asparaginase; and enzymatic assays for Asn-oxo-acid aminotransferase activity in parasite lysates. Whichever route operates, neither is required to account for the bioenergetic superiority of Asn over Asp, which the difference in uptake rates explains on its own.

The relevance of this high-capacity uptake system is best appreciated in the light of the parasite’s own ability to synthesize Asn. *T. cruzi*, like *T. brucei* and *L. infantum*, possesses an active asparagine synthetase A (AS-A), an enzyme absent from humans that catalyses the ATP-dependent amidation of Asp using either ammonia or Gln as the nitrogen donor (Loureiro, Faria et al. 2013, Faria, Loureiro et al. 2016). Nevertheless, RNAi knockdown in *T. brucei* and targeted null mutants in *L. infantum* showed that AS-A is dispensable for proliferation and infectivity under standard conditions, because these parasites meet their Asn requirements by taking the amino acid up from the host or the culture medium; auxotrophy, manifested as impaired proliferation and accumulation of cells in G0/G1, becomes apparent only when endogenous synthesis is blocked under severe extracellular Asn limitation (Loureiro, Faria et al. 2013, Faria, Loureiro et al. 2016). Consistently, Asn is, together with Ser, Thr, His, and Gln, among the first amino acids depleted from the medium by proliferating epimastigotes (Faria, Eufrasio et al. 2025), indicating that AS-A alone does not satisfy cellular demand. The transport system described here provides the molecular basis for this preferential scavenging. In *Leishmania* spp., NMR-based metabolomics further revealed interspecific differences in Asn content and assigned the amino acid a role in ammonia recycling and cellular homeostasis (Tabrizi, Seyyed Tabaei et al. 2021), a function not yet explored in *T. cruzi* or *T. brucei* and well worth examining in light of the NH_3_ released by both Asn catabolic routes proposed here.

In summary, *T. cruzi* relies on extracellular Asn not only as an anabolic building block but also as a genuine catabolic fuel for energy transduction under nutrient-restricted conditions, acquired through a high-capacity, H^+^-driven, low-specificity permease whose activity is highest in the mammalian stages. The bioenergetic advantage of Asn over Asp arises from the combination of a far more efficient entry into the cell and a broader catabolic routing that converges on more than one point of the TCA cycle and leaves Ala excretion as its signature. This metabolic flexibility fits the life cycle of a parasite that repeatedly encounters fluctuating nutrient availability in the vector gut and in the host cell cytoplasm, and it adds Asn metabolism, in particular the human-absent AS-A and the candidate ω-amidases identified here, to the list of trypanosomatid-specific metabolic features that deserve attention as potential chemotherapeutic targets.

## Acknowledgments

This work was funded by the São Paulo Research Foundation (FAPESP), Brazil, Process Number 2021/12938-0, and the Conselho Nacional de Pesquisas Científicas e Tecnológicas (CNPq) grant 304118/2026-5, both awarded to A.M.S., the Centre National de la Recherche Scientifique (CNRS) and University of Bordeaux, Agence National de Recherche (ANR) through the ADIPOTRYP grant ANR-19-CE15-0004 (awarded to F.B.), TRYPADIFF grant ANR-23-CE15-0040-01 (awarded to F.B.), the Laboratoire d’Excellence through the LabEx ParaFrap grant ANR-11-LABX-0024 (awarded to F.B.), and the “Fondation pour le Recherche Médicale” (FRM) grant EQU201903007845 (awarded to F.B.). M.B.A. is a FAPESP fellow with project 2022/16078-8.

## References

Alencar, M. B., R. Girard and A. M. Silber (2020). “Measurement of Energy States of the Trypanosomatid Mitochondrion.” Methods Mol Biol 2116: 655–671.

Alencar, M. B., R. M. B. M. Girard, M. Crispim, C. G. Baptista, M. Biran, F. Bringaud and A. M. Silber (2025). “The role of l-serine and l-threonine in the energy metabolism and nutritional stress response of Trypanosoma cruzi.” mSphere 10(3): e0098324.

Alencar, M. B., S. Marsiccobetre, A. C. Mengarda, M. S. Ballari and A. M. Silber (2025). “Energy metabolism in Trypanosoma cruzi: the validated and putative bioenergetic and carbon sources.” mBio 16(6): e0221524.

Almeida-de-Faria, M., E. Freymuller, W. Colli and M. J. Alves (1999). “*Trypanosoma cruzi*: characterization of an intracellular epimastigote-like form.” Exp Parasitol 92(4): 263–274.

Barisón, M. J., F. S. Damasceno, B. S. Mantilla and A. M. Silber (2016). “The active transport of histidine and its role in ATP production in Trypanosoma cruzi.” J Bioenerg Biomembr 48(4): 437–449.

Berger, L. C., J. Wilson, P. Wood and B. J. Berger (2001). “Methionine regeneration and aspartate aminotransferase in parasitic protozoa.” J Bacteriol 183(15): 4421–4434.

Bualuang, A. and A. Incharoensakdi (2015). “Growth enhancing effect of exogenous glycine and characterization of its uptake in halotolerant cyanobacterium Aphanothece halophytica.” World J Microbiol Biotechnol 31(2): 379–384.

Camargo, E. P. (1964). “Growth and Differentiation in *Trypanosoma cruzi*. I. Origin of Metacyclic Trypanosomes in Liquid Media.” Rev Inst Med Trop Sao Paulo 6: 93–100.

Canepa, G. E., L. A. Bouvier, U. Urias, M. R. Miranda, W. Colli, M. J. Alves and C. A. Pereira (2005). “Aspartate transport and metabolism in the protozoan parasite Trypanosoma cruzi.” FEMS Microbiol Lett 247(1): 65–71.

Cannata, J. J. and J. J. Cazzulo (1984). “The aerobic fermentation of glucose by *Trypanosoma cruzi*.” Comp Biochem Physiol B 79(3): 297–308.

Cazzulo, J. J., B. M. Franke de Cazzulo, J. C. Engel and J. J. Cannata (1985). “End products and enzyme levels of aerobic glucose fermentation in trypanosomatids.” Mol Biochem Parasitol 16(3): 329–343.

Cazzulo, J. J., S. M. Juan and E. L. Segura (1977). “Glutamate dehydrogenase and aspartate aminotransferase in *Trypanosoma cruzi*.” Comp Biochem Physiol B 56(3): 301–303.

Contreras, V. T., J. M. Salles, N. Thomas, C. M. Morel and S. Goldenberg (1985). “In vitro differentiation of Trypanosoma cruzi under chemically defined conditions.” Mol Biochem Parasitol 16(3): 315–327.

Damasceno, F. S., M. J. Barison, M. Crispim, R. O. O. Souza, L. Marchese and A. M. Silber (2018). “L-Glutamine uptake is developmentally regulated and is involved in metacyclogenesis in Trypanosoma cruzi.” Mol Biochem Parasitol 224: 17–25.

Faria, J., I. Loureiro, N. Santarem, S. Macedo-Ribeiro, J. Tavares and A. Cordeiro-da-Silva (2016). “Leishmania infantum Asparagine Synthetase A Is Dispensable for Parasites Survival and Infectivity.” PLoS Negl Trop Dis 10(1): e0004365.

Faria, J. D. N., A. G. Eufrasio, M. Fagundes, A. Lobo-Rojas, L. Marchese, C. C. de Lima Silva, E. H. S. Bezerra, G. F. Mercaldi, M. R. Alborghetti, M. L. Sforca and A. T. Cordeiro (2025). “Inhibition of L-threonine dehydrogenase from Trypanosoma cruzi reduces glycine and acetate production and interferes with parasite growth and viability.” J Biol Chem 301(2): 108080.

Girard, R. M. B. M., M. Crispim, M. B. Alencar and A. M. Silber (2018). “Uptake of l-Alanine and Its Distinct Roles in the Bioenergetics of Trypanosoma cruzi.” mSphere 3(4): e00338–00318.

Guarneri, A. A., C. Lazzari, A. A. P. Xavier, L. Diotaiuti and M. G. Lorenzo (2003). “The effect of temperature on the behaviour and development of Triatoma brasiliensis.” Physiological Entomology 28(3): 185–191.

Hoare, S. R. J. (2004). Analyzing Kinetic Binding Data. Assay Guidance Manual. S. Markossian, A. Grossman, H. Baskir et al. Bethesda (MD).

Jimenez, V. (2014). “Dealing with environmental challenges: mechanisms of adaptation in Trypanosoma cruzi.” Res Microbiol 165(3): 155–165.

Lehmann, D. L. (1963). “Comparative Utilization of Carbohydrates by Culture Forms of Trypanosoma (Schizotrypanum) Cruzi and T. Ranarum.” Ann Trop Med Parasitol 57: 232–234.

Loureiro, I., J. Faria, C. Clayton, S. M. Ribeiro, N. Roy, N. Santarem, J. Tavares and A. Cordeiro-da-Silva (2013). “Knockdown of asparagine synthetase A renders Trypanosoma brucei auxotrophic to asparagine.” PLoS Negl Trop Dis 7(12): e2578.

Manchola, N. C., L. N. Rapado, M. J. Barison and A. M. Silber (2016). “Biochemical Characterization of Branched Chain Amino Acids Uptake in Trypanosoma cruzi.” J Eukaryot Microbiol 63(3): 299–308.

Manchola, N. C., A. M. Silber and C. Nowicki (2018). “The Non-Canonical Substrates of Trypanosoma cruzi Tyrosine and Aspartate Aminotransferases: Branched-Chain Amino Acids.” J Eukaryot Microbiol 65(1): 70–76.

Mantilla, B. S., L. S. Paes, E. M. Pral, D. E. Martil, O. H. Thiemann, P. Fernandez-Silva, E. L. Bastos and A. M. Silber (2015). “Role of Delta1-pyrroline-5-carboxylate dehydrogenase supports mitochondrial metabolism and host-cell invasion of *Trypanosoma cruzi*.” J Biol Chem 290(12): 7767–7790.

Marchese, L., J. F. Nascimento, F. S. Damasceno, F. Bringaud, P. A. M. Michels and A. M. Silber (2018). “The Uptake and Metabolism of Amino Acids, and Their Unique Role in the Biology of Pathogenic Trypanosomatids.” Pathogens 7(2).

Marciano, D., C. Llorente, D. A. Maugeri, C. de la Fuente, F. Opperdoes, J. J. Cazzulo and C. Nowicki (2008). “Biochemical characterization of stage-specific isoforms of aspartate aminotransferases from *Trypanosoma cruzi* and *Trypanosoma brucei*.” Mol Biochem Parasitol 161(1): 12–20.

Marciano, D., D. A. Maugeri, J. J. Cazzulo and C. Nowicki (2009). “Functional characterization of stage-specific aminotransferases from trypanosomatids.” Mol Biochem Parasitol 166(2): 172–182.

Martín-Escolano, J., C. Marín, M. J. Rosales, A. D. Tsaousis, E. Medina-Carmona and R. Martín-Escolano (2022). “An Updated View of the Trypanosoma cruzi Life Cycle: Intervention Points for an Effective Treatment.” ACS Infect Dis 8(6): 1107–1115.

Melo, R. F. P., A. A. Guarneri and A. M. Silber (2020). “The Influence of Environmental Cues on the Development of Trypanosoma cruzi in Triatominae Vector.” Front Cell Infect Microbiol 10: 27.

Minning, T. A., D. B. Weatherly, J. Atwood, 3rd, R. Orlando and R. L. Tarleton (2009). ”The steady-state transcriptome of the four major life-cycle stages of Trypanosoma cruzi.” BMC Genomics 10: 370.

Mosmann, T. (1983). “Rapid colorimetric assay for cellular growth and survival: application to proliferation and cytotoxicity assays.” J Immunol Methods 65(1-2): 55–63.

Paes, L. S., B. Suárez Mantilla, F. M. Zimbres, E. M. Pral, P. Diogo de Melo, E. B. Tahara, A. J. Kowaltowski, M. C. Elias and A. M. Silber (2013). “Proline dehydrogenase regulates redox state and respiratory metabolism in Trypanosoma cruzi.” PLoS One 8(7): e69419.

Pagura, L., P. C. Dumoulin, C. C. Ellis, M. T. Mendes, I. L. Estevao, I. C. Almeida and B. A. Burleigh (2023). “Fatty acid elongases 1-3 have distinct roles in mitochondrial function, growth, and lipid homeostasis in Trypanosoma cruzi.” J Biol Chem 299(6): 104715.

Silber, A. M., R. R. Tonelli, C. G. Lopes, N. Cunha-e-Silva, A. C. Torrecilhas, R. I. Schumacher, W. Colli and M. J. Alves (2009). “Glucose uptake in the mammalian stages of Trypanosoma cruzi.” Mol Biochem Parasitol 168(1): 102–108.

Silber, A. M., R. R. Tonelli, M. Martinelli, W. Colli and M. J. Alves (2002). “Active transport of L-proline in *Trypanosoma cruzi*.” J Eukaryot Microbiol 49(6): 441–446.

Souza, R. O. O., F. S. Damasceno, S. Marsiccobetre, M. Biran, G. Murata, R. Curi, F. Bringaud and A. M. Silber (2021). “Fatty acid oxidation participates in resistance to nutrient-depleted environments in the insect stages of Trypanosoma cruzi.” PLoS Pathog 17(4): e1009495.

Sylvester, D. and S. M. Krassner (1976). “Proline metabolism in *Trypanosoma cruzi* epimastigotes.” Comp Biochem Physiol B 55(3B): 443–447.

Sylvester, D. and S. M. Krassner (1976). “Proline metabolism in Trypanosoma cruzi epimastigotes.” Comp Biochem Physiol B 55(3B): 443–447.

Tabrizi, F., S. J. Seyyed Tabaei, N. Ali Ahmadi and A. Arefi Oskouie (2021). “A Nuclear Magnetic Resonance-Based Metabolomic Study to Identify Metabolite Differences between Iranian Isolates of Leishmania major and Leishmania tropica.” Iran J Med Sci 46(1): 43–51.

Teixeira, M. M. and N. Yoshida (1986). “Stage-specific surface antigens of metacyclic trypomastigotes of *Trypanosoma cruzi* identified by monoclonal antibodies.” Mol Biochem Parasitol 18(3): 271–282.

Tonelli, R. R., A. M. Silber, M. Almeida-de-Faria, I. Y. Hirata, W. Colli and M. J. Alves (2004). “L-proline is essential for the intracellular differentiation of Trypanosoma cruzi.” Cell Microbiol 6(8): 733–741.

Urbina, J. A. and A. Crespo (1984). “Regulation of energy metabolism in *Trypanosoma* (*Schizotrypanum*) *cruzi* epimastigotes. I. Hexokinase and phosphofructokinase.” Mol Biochem Parasitol 11: 225–239.

Wang, X., W. Gong, X. Xiong, X. Jia and J. Xu (2024). “Asparagine: A key metabolic junction in targeted tumor therapy.” Pharmacol Res 206: 107292.

WHO. (2026). “Chagas disease (also known as American trypanosomiasis).” Facts Sheet, 2026.

Wood, D. E. (1975). “Trypanosoma cruzi: fatty acid metabolism in vitro.” Exp Parasitol 37(1): 60–66.

Wood, D. E. and E. L. Schiller (1975). “Trypanosoma cruzi: comparative fatty acid metabolism of the epimastigotes and trypomastigotes in vitro.” Exp Parasitol 38(2): 202–207.

Zeledon, R. (1960). “Comparative physiological studies on four species of hemoflagellates in culture. II. Effect of carbohydrates and related substances and some amino compounds on the respiration.” J Parasitol 46: 541–551.

